# Tat-dependent DDX3 recruitment drives global structural remodelling of the HIV-1 5’-UTR

**DOI:** 10.64898/2026.12.01.770232

**Authors:** Shannon Ward, Alex Childs, Eryk Gadomski, Hanieh Abedini, Dinh Thein Kim Ly, Sylvain De Breyne, Ivan Lomakin, Aditi N Borkar

**Author notes:** Corresponding author Address: Biosciences Building, Department of Biochemistry, Institute of Systems, Molecular and Integrative Biology, University of Liverpool, Liverpool L69 7ZB, UK.

## Abstract

Conformational switching of the HIV-1 5′ untranslated region (5′-UTR) regulates the balance between translation, genome dimerisation and packaging of the viral full-length transcript. Although the host DEAD-box helicase DDX3 and the viral transactivator Tat are both required for efficient HIV-1 gene expression, the mechanism by which they cooperate to promote translation remains unresolved. Here, we combine quantitative binding assays, computational biophysics and cryogenic OrbiSIMS-guided structural modelling to define how Tat promotes DDX3 engagement and remodelling of the 5′-UTR. Tat-induced remodelling of the TAR apical region alleviates steric constraints on DDX3 binding and increases DDX3 affinity for TAR by approximately three orders of magnitude. DDX3 binding shifts the 5′-UTR from a branched multiple hairpin ensemble towards a conformation characterised by local TAR unwinding, long-range interactions between the PolyA, U5 and SL1 regions, and occlusion of elements required for genome dimerisation and packaging. Together, these findings provide a structural framework for Tat- and DDX3-dependent translational regulation of HIV-1 and establish cryogenic OrbiSIMS integrated with molecular simulations as a powerful approach for resolving conformationally heterogeneous RNA ensembles.

## INTRODUCTION

The 5’ untranslated region (UTR) of HIV viral mRNA is a remarkable regulatory element (1). It controls the fate of the full-length mRNA through conformational switching mechanism (2–4) (**Supplementary Information 1a**), where the canonical conformation (previously termed branched multiple hairpin structure) promotes dimerisation and packaging of the full-length genomic RNA (5). Here, the 5’ cap is sequestered within the TAR stem-loop element and not available for binding by the host translational machinery. On the other hand, an alternative conformation (previously termed long distance interaction structure) is a translation competent monomeric form that contains an exposed 5’ cap and long-range interactions between polyA, SL1 and U5 elements of the 5’ UTR. It is established that the number of G at the 5’ end dictates these conformational states (3, 6), where 1G/2G transcripts are predominantly dimerisation promoting whereas the 3G is translation competent (7).

Independent of the 5’ guanosine count, the HIV 5’ UTR RNAs are also demonstrated to not exist as a single rigid conformer but rather as a Boltzmann ensemble of different conformations that transit through various metastable structures (3, 8, 9). Importantly, the Trans-Activation Response (TAR) stem-loop structure at the proximal end of the 5’-UTR remains consistent despite the different conformations adopted by the UTR. Dynamic ensemble modelling (8) suggests that TAR helical stem and metastable nucleotide pairing in the Polyadenylation Signal Hairpin (PolyA) region are fundamental input constraints determining the accessibility of 5′-Cap for translation (5) which underlies structural constraints in translation initiation by forming a barrier against canonical ribosome recruitment and accessibility of the m7G cap (10).

Host factors and viral proteins have been shown to assist remodelling of the 5’-UTR and facilitate genome packaging or ribosome recruitment for viral RNA translation. The nucleocapsid (NC) protein and tRNAlys3 primer act as chaperones that induce structural rearrangements, such as exposing the dimerization initiation signal (DIS) for dimerisation or refolding specific domains like the PBS (4). For ribosome recruitment, one complex comprises cap binding protein 80 (CBP80) (utilised for nuclear export), Rev and eIF4A (11) and the other consists of DDX3, eIF4G, and PABP. The DDX3-mediated mechanism is the best characterised. DDX3, is a human DEAD-box RNA helicase. It comprises of two RecA-like domains joined by a flexible linker allowing the domains to change orientations (**Supplementary Information 1d**), which is critical for their RNA unwinding function. While similar in structure to eIF4A (which is a crucial protein in the canonical eukaryotic pre-initiation complex), DDX3 has long disordered N- and C-terminal extension and a 10 amino acid insertion which is critical for its binding to TAR RNA (12). DDX3 binds dsRNA oligonucleotides as a dimer or trimer and can separate the short strands with a single unhydrolysed molecule of ATP (13).

DDX3 is recruited to the TAR hairpin by HIV Tat protein (14) and facilitates cap-dependent translation by unwinding TAR and loading the 43S preinitiation complex (15). This ATP-dependent process occurs within cytoplasmic RNA granules containing DDX3, eIF4G, PABP, and HIV gRNA (16). Notably, DDX3 binds the m7G cap independently of eIF4E, functionally substituting for it (16) and is specifically required due to the presence of the stable hairpin structure immediately at the 5’ end of the 5’-UTR rather than for general RNA unwinding during translation (15).

Although DDX3 is established as a host factor required for HIV-1 replication and has been implicated in TAR-dependent translation initiation, the molecular basis by which Tat potentiates DDX3–TAR engagement and the structural consequences of DDX3 binding for the local TAR and global 5’-UTR architecture remain unresolved. In the present work, we combine quantitative binding assays with steered molecular dynamics simulations to demonstrate that Tat remodelling of TAR apical region converts it into a DDX3-compatible conformation, enhancing DDX3 binding affinity to TAR by approximately 3-logfold. Upon binding, DDX3 drives a near-complete shift of the 5’-UTR into a distinct conformation, which is characterised by local TAR unwinding, long-range PolyA-SL1·U5 base-pairing interactions that sequester the DIS, and exposure of the 5′ cap and AUG for ribosome engagement. Together, these findings provide the first integrated structural and mechanistic framework for Tat- and DDX3-dependent translational control of the HIV-1 genome, with implications for how the virus coordinates translation, dimerisation, and packaging from a single structured RNA.

## MATERIALS AND METHODS

### RNA in vitro transcription

The sequence of the HIV 5’-UTR was derived from GenBank Accession ID AF033819.3 (nucleotides 1-356). This sequence has a natural HindIII restriction enzyme cut site in the polyA region and thus was cloned in pGEX-4T backbone using BAMHI as the 5’ cutter and EcoRI as the 3’ cutter through commercial gene synthesis (GenScript, UK) and directional cloning. A 7-nucleotide linker sequence GGATAAT was also incorporated between the T7 promoter and 5’-UTR start site to remove the intrinsic conformational bias of the UTR sequence and probe the structural effects induced by DDX3. The linker also enhance the in vitro transcription (IVT) yield as previously demonstrated (17). The vector with the 5’-UTR insert was reconstituted in 20 µL of DEPC water to a final concentration of 200 ng/μL and maintained as stocks in DH5α competent cells (Thermo Scientific Catalog number: EC0112).

To generate linear templates for IVT reactions, the plasmids were amplified using GeneJet Plasmid miniprep kit (Thermo Scientific Catalogue number K0502) following manufacturer’s instructions and linearised using EcoRI (New England Biolabs, Catalogue Number R31015). The linearised templates were concentrated to approximately 200 ng/µL using SpinVac Vacuum Concentrator set at 30°C for 1 hr and used for IVT reactions with the Promega RiboMAX Large Scale RNA Production System – T7 (Promega, Catalogue Number P1280) according to the manufacturer’s instructions. The RNA yield from IVT was monitored as a time series from 30 mins to 24 hrs using Qubit 4 Fluorometer (Thermo Fisher/Invitrogen, Broad Range Assay Kit, Catalogue Number: Q10210) to optimise the time of incubation, following which the IVT template was digested using DNase I (RNase-free) for 15 minutes at 37°C. The IVT RNA was subsequently purified using Monarch® Spin RNA Cleanup Kit (New England Biolabs, Catalogue Number: T2040), following manufacturer’s instructions. The quality (size and homogeneity) of the IVT product was assessed using Agilent TapeStation analysis at DeepSeq Next Generation Sequencing Facility University of Nottingham and validated using sequencing using Eurofins Genomics.

### Protein expression and purification

The DDX3X construct was obtained using commercial gene synthesis (GenScript USA) and cloned into pET28 backbone downstream of an SMT3 domain using In-Fusion cloning (TaKaRa Catalogue Number 638945) according to manufacturer’s instructions. The Tat construct containing amino acids 1-86 in pGEX-4T1 vector backbone was a gift from Professor Matthias Geyer, University of Bonn, Germany. Both plasmids were amplified and maintained as stocks in *E. coli* DH5α cells.

For heterologous protein expression of DDX3, the plasmids were transformed into *E. coli* BL21 cells. Cultures were grown in LB medium supplemented with Kanamycin (50 µg/ml) to an OD₆₀₀ of 0.6-0.8, cooled to 30°C, and protein expression induced with 0.3 mM IPTG for 3 h. Post expression, cells were harvested by centrifugation, washed with PBS, and sonicated in buffer containing 50 mM Tris-HCl (pH 8.3), 250 mM NaCl, 10% (v/v) glycerol, 20 mM imidazole, and 2 mM β-mercaptoethanol supplemented with protease inhibitors. The lysate was clarified by centrifugation at 20000 RPM at 4°C for 60 minutes and the clarified lysate was further filtered using 0.45µm filters before loading onto a HisTrap HP column for purification by Ni²⁺ affinity chromatography using an ÄKTAXpress system. Unbound proteins were removed by washing the column with a wash buffer (50mM Tris-HCl pH 8.3, 1M NaCl, 10% glycerol, 20mM imidazole, 2mM β-mercaptoethanol), and the DDX3 protein was eluted with an imidazole gradient (up to 500mM). Fractions containing DDX3 were concentrated using Amicon^®^ Ultra Centrifugal Filter with 10 kDa molecular weight cutoff. The SMT3 tag was removed by overnight incubation at 4 °C with SUMO protease (20 U mg⁻¹ protein). The sample was diluted to 50 mM NaCl and subjected to anion exchange chromatography (HiTrap Q HP). Protein was eluted with a 0-2 M NaCl gradient. Fractions containing DDX3 were pooled, concentrated (final concentration 9.57 mg ml⁻¹), flash-frozen in liquid nitrogen, and stored at −80 °C. Protein purity (>90%) was confirmed by SDS-PAGE.

For heterologous expression and purification of Tat protein, the plasmid was transformed into *E. coli* BL21 cells and cultures were grown in terrific broth supplemented with Ampicillin (100 µg/ml) to an OD₆₀₀ of 0.6–0.8, cooled to 30 °C, and protein expression was induced with 1mM IPTG for 6 h. Cells were harvested and lysed as described for DDX3 but in PBS buffer (pH 7.3). Clarified lysate was loaded onto glutathione Sepharose 4B resin column washed with PBS buffer and eluted by incubating in elution buffer (50mM Tris-HCl (pH 8.0), 30mM GSH). GST-tag was cleaved using TEV protease and separated from Tat using gel filtration on Superdex 200 Increase column (Cytiva) in 50 mM HEPES, pH 7.5, 150mM NaCl and 5mM β-mercaptoethanol. Fractions containing Tat were concentrated to 4.3 mg ml⁻¹, flash-frozen in liquid nitrogen, and stored at −80 °C. Protein purity (>90%) was confirmed by SDS-PAGE.

### Biochemical analysis of RNA-protein interactions

#### Electrophoretic mobility shift assay

TAR-DDX3 interactions were assessed by electrophoretic mobility shift assay (EMSA) using native polyacrylamide gels. Four distinct TAR RNA constructs were obtained via commercial chemical synthesis (Integrated DNA Technologies): 1. TAR29:GGCAGAUCUGAGCCUGGGAGCUCUCUGCC, 2. TAR38:GUUAGACCAGAU CUGAGCCUGGGAGCUCUCUGGCUAAC, 3. TAR31duplex: strand1 GGGUCUCUCUGG UUAG and strand2 CUAACUAGGGAACCC, 4. TAR53duplex: strand1 GGGUCUCUC UGGUUAGACCAGAUCUGAGC and strand2 GCUCUCUGGCUAACUAGGGAACCC) and 5′-end radiolabelled individually using [γ-³²P]-ATP and T4 polynucleotide kinase. Briefly, 20 pmol RNA was incubated with 20 pmol [γ-³²P]-ATP (6000 Ci mmol⁻¹), 1× kinase buffer, and 10 U T4 PNK (Roche) in a total reaction volume of 20 μL for 30 min at 37 °C. Labelled RNA was purified using a Sephadex® G-50 to remove unincorporated nucleotide, and incorporation efficiency was determined by scintillation counting.

Binding reactions (10 µL) were assembled in a buffer containing 20mM HEPES, 50mM KCl, 50mM NaCl, 5mM DTT, and 5mM MgCl₂. Radiolabelled RNA (412 cpm) was incubated with recombinant DDX3 protein at the indicated concentrations. Reactions were incubated for 5 min at 37°C followed by 20 min at room temperature, then placed on ice prior to electrophoresis. Samples were mixed with native loading buffer (final composition: 0.0625 M Tris-HCl pH 6.8, 10% glycerol, 0.01% bromophenol blue) and resolved on 6% native polyacrylamide gels (19:1 acrylamide:bis-acrylamide) prepared in 1× TBE buffer. Gels were pre-run for 1 hr at 150 V at 4 °C and electrophoresed at 150 V for 2-4 h in a cold room using 1× TBE as running buffer. Following electrophoresis, gels were fixed in 10% methanol and 10% acetic acid for 10 min, dried under vacuum for 1 hr, and exposed to autoradiography imaging plate for 24-48 hr. Signals were visualised using a Typhoon/Storm 860 imaging system.

#### Indirect ELISA

TAR RNA (500 nM) was immobilised onto RNase-free 96-well plates using DNA coating solution (Thermo Fisher) and incubated overnight at 4 °C. Wells were washed and blocked for 1 hr at room temperature using blocking buffer (Invitrogen ELISA Buffer Kit, Catalog number CNB0011). Tat was diluted in blocking buffer and incubated in coated wells for 1 hr at room temperature with gentle agitation. Wells were washed extensively before being incubated with DDX3 in blocking buffer. In premixed conditions, DDX3 and Tat were combined and added sequentially. After sufficient washing, bound proteins were detected using polyclonal anti-DDX3 (Proteintech Europe 11115-1-AP-150UL) at manufacturer-recommended dilutions, followed by HRP-conjugated goat anti-rabbit IgG (Proteintech SA00001-2). After washing, TMB substrate (BioRad 1662402EDU) was added and the reaction developed for 15–30 min before termination with 0.16 M H₂SO₄. Absorbance was measured at 450 nm using a Varioskan plate reader. Control wells were included to assess background and non-specific binding. Negative controls included wells without immobilised RNA, omission of primary antibody, and secondary antibody–only conditions to assess background signal and non-specific interactions. ELISA data were analysed using GraphPad Prism by nonlinear regression (four-parameter logistic model; log[dose] vs. response, variable slope).

#### Förster resonance energy transfer (FRET) helicase assay

The helicase activity of DDX3 was assessed using a fluorescence resonance energy transfer (FRET)-based RNA unwinding assay. A doubly labelled dsRNA substrate was generated by annealing two complementary RNA oligonucleotides: 5′-UUUUUUUUUUUUUUAGUACCGCCACCCUCAGAACC[Cy3]-3′ and 5′-[Cy5]GGUUCUGAGGGUGGCGGUACUA-3′ (GenScript, UK). The oligonucleotides were mixed to final concentrations of 5 µM and 6 µM, respectively, heated to 95°C for 30 s, and allowed to cool gradually to room temperature over 1 hr to facilitate duplex formation. For helicase assays, 20 nM labelled dsRNA was incubated with 200 nM unlabelled competitor ssDNA (5′-TAGTACCGCCACCCTCAGAACC-3′). Where indicated, ATP or the non-hydrolysable ATP analogue AMP-PNP was added to a final concentration of 2 mM. Purified DDX3 was added in a serial dilution series, and fluorescence measurements were acquired using a VarioSkan Flash plate reader (Thermo Fisher Scientific) with excitation at 540 nm and emission at 665 nm. Baseline fluorescence was recorded prior to DDX3 addition and measured again following incubation with the protein. RNA unwinding was quantified as the percentage change in fluorescence relative to the initial signal, with increased fluorescence corresponding to disruption of the Cy3–Cy5 FRET pair and therefore unwinding of the duplex RNA substrate.

### Steered Molecular Dynamics and Umbrella Sampling Analysis

Starting structures of TAR-DDX3 and TAR-Tat-DDX3 complexes used in the molecular dynamics (MD) simulations were generated using the HDOCK web server (18). RCSB PDB IDs 1ANR (19), 6MCE (20) and 6O5F (13) were used as inputs for apo TAR RNA, Tat bound TAR RNA and pre-unwound state of DDX3, respectively. Binding residues (181,183, 201, 202, 451, 473, 480, 498, 520, 551, 578, 579) were specified based on prior analysis of DDX3 protein binding to RNA constructs. All MD simulations were performed using GROMACS (versions 2021.2–2021.4) and using the AMBER99SB-ILDN force field for proteins and AMBER94 parameters for nucleic acids. Systems were solvated in explicit SPC water model in a dodecahedral box with appropriate dimensions to accommodate pulling simulations and avoid periodic boundary artefacts, and neutralised with Na⁺ and Cl⁻ ions and a further addition of 5 mM MgCl₂. The systems were first energy minimised using the steepest descent algorithm followed by LBFGS and initially equilibrated for 20ps with position restraints on the solute to relax the solvent molecules in the simulation box. Next, systems were equilibrated under NVT (constant volume) and subsequently NPT (constant pressure) ensembles at 298 K until stable temperature and pressure were achieved. Protein/RNA and solvent components were coupled separately to the thermostat.

Steered MD simulations were performed as described previously (21) to dissociate TAR RNA from the DDX3 protein along a defined reaction coordinate. Configurations were extracted uniformly along from the pulling trajectory (∼0.15 nm spacing; ∼40 windows spanning 1–7.2 nm) and were subsequently selected for umbrella sampling, where each configuration was equilibrated for 100 ps under NPT conditions followed by production simulation for 10 ns. Finally, the potential of mean force (PMF) was calculated from the sampled trajectories using the Weighted Histogram Analysis Method (WHAM) implemented in GROMACS.

### Cryogenic OrbiSIMS sample preparation, data collection and processing

Cryogenic OrbiSIMS was performed as previously described (22). Briefly, 1 μl of 100 nM RNA in OrbiSIMS optimised buffer (1x PBS, 7.5% glycerol, 5 mM MgCl_2_) was spotted onto a 50 nM layer of gold adhered to a 3D printed sample holder and allowed to absorb as a monolayer for 45 s before blotting excess sample away. The sample holder was then plunge frozen in liquid nitrogen using a VCT/VCM system and the samples transferred to the OrbiSIMS instrument under frozen-hydrated conditions. For DDX3 remodelling analysis, 100 nM of the 5’-UTR RNA was reconstituted with 1 µM DDX3 and 1 µM Tat in OrbiSIMS optimised buffer (1x PBS, 7.5% glycerol, 5 mM MgCl_2_).

All OrbiSIMS data was collected under cryogenic conditions at −150 °C. Single beam 20 keV Ar3000+ with Orbitrap Q Exactive analyser were used for all measurements and the current of the primary beam was 230 pA, total ion dose was 3.65 × 1013 ion/cm^2^ and probed surface area was 200×200 µm. For all Orbitrap data, mass spectral information was collected in the range m/z = 150 − 2250. The mass resolving power of the Orbitrap analyser was set to 240,000 at m/z = 200. Electron flood gun and argon gas flooding were used for charge compensation and the target potential was set to −57 V. Mass calibration of the Q Exactive instrument was performed once a day using silver cluster ions.

For each sample, data was collected in three replicates in the negative polarity. Data from empty sample wells and those containing the OrbiSIMS optimised buffer were used as reference for filtering true positive peaks from the sample spectrum. Due to the adsorption of the samples as a thin layer, the complete sample was sputtered away in about 20–30 scans, with each measurement lasting a couple of minutes to complete.

IonToF SurfaceLab 7 was used to extract peak lists from the raw spectra and all subsequent analysis was performed using MATLAB 2021a53 and BASH shell scripting. The peak lists were first pre-processed to retain overlapping m/z values between the three technical replicates and to remove those overlapping with the reference spectrum. These pre-processed peaks were assigned to respective IGR RNA fragments using an in-house algorithm (22, 23) and the assignment frequencies for each residue were converted to pseudo-energies for restraining 2D RNA folding using Fold algorithm in RNAstructure (24) suite as previously described (22). The restrained 2D structure was subsequently used as inputs for 3D modelling in trRosettaRNA (25).

## RESULTS

### Tat-dependent conformational remodelling of TAR RNA enhances DDX3 binding affinity

DDX3 binds to RNA non-specifically through the sugar phosphates. Prior studies have also established that deletion of the TAR stem abolishes the dependency on DDX3 for translation, whereas its introduction in heterologous reporter constructs leads to DDX3-dependent translation initiation (15). These observations collectively indicate that the TAR stem-loop is the structural determinant that makes HIV-1 mRNA translation initiation dependent on host DDX3. To investigate whether DDX3 recognises specific structural features within the 57-nucleotide long TAR stem-loop, we performed an electrophoretic mobility shift assay (EMSA) of DDX3 binding to TAR-derived constructs of distinct lengths and structural features (**Figure 1**a, additional description in Materials and Methods). Under all tested conditions, DDX3 exhibited weak intrinsic affinity for TAR, with detectable binding only at concentrations in the 100 µM range, irrespective of the TAR variant used.

**Figure 1:**
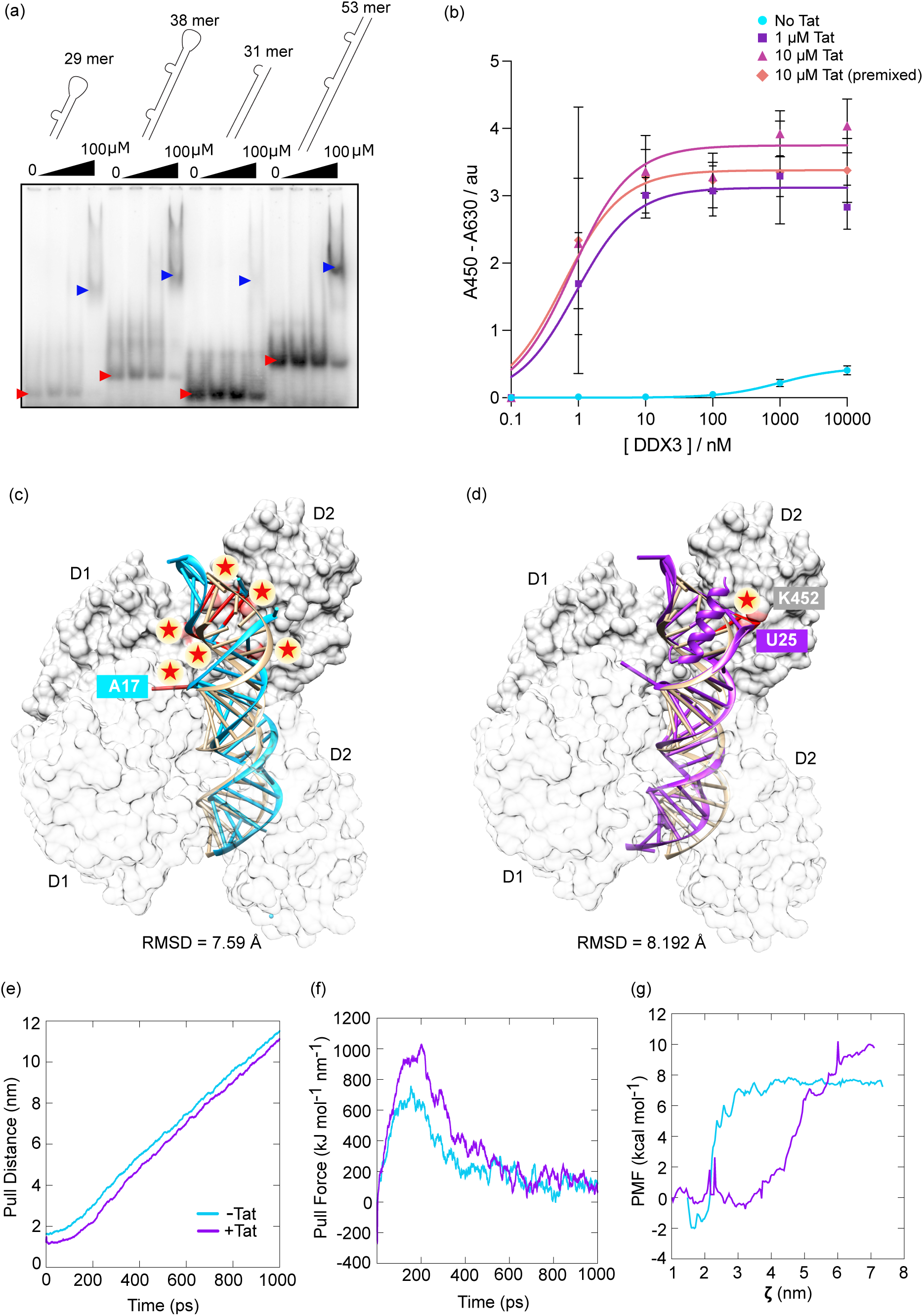
Tat-dependent enhancement of DDX3-TAR interaction. (a) Electrophoretic mobility shift assay of increasing concentrations of DDX3 incubated with four TAR-derived constructs of varying lengths and structural features: 29-mer apical stem-loop region, 38-mer apical stem-loop with extended lower stem, 31-mer apical duplex without the loop and 53-mer full-length duplex without the apical loop. Across all constructs, discrete shift was only observed at the highest DDX3 concentration tested (100 µM range) indicating that DDX3 possesses weak intrinsic affinity for TAR RNA, independent of the specific structural motif presented. (b) Concentration-dependent binding curves derived from indirect ELISA for estimating apparent dissociation constant (K_D_) of the DDX3-TAR interaction. In the presence of Tat, the apparent K_D_ decreases by 3-fold magnitude, indicating a ∼1000x increase in DDX3 affinity to TAR RNA, consistent with a Tat-dependent mechanism of DDX3-TAR recruitment. (c-d) Structural docking of apo TAR (c) and the Tat-TAR (d) crystal structures into the closed conformation of DDX3 (PDB: 6O5F). TAR RNA is rendered in ladder representation; the Tat peptide is shown in ribbon representation; the DDX3 dimer is depicted as a molecular surface with chain A coloured white and chain B grey. RecA domains 1 (D1) and 2 (D2) are labelled for both chains. Apo TAR is coloured cyan, the Tat-bound TAR magenta, and the ideal A-form RNA duplex from PDB: 6O5F is coloured tan. Regions of steric clashes are indicated with red stars and the corresponding residues are coloured red on both the DDX3 surface and the TAR molecule. The root mean square deviation (RMSD) between each docked TAR structure and the ideal A-form helix is indicated beneath the respective panel. Collectively, the docking analysis demonstrates that Tat-induced remodelling of the TAR apical region resolves steric clashes with the RNA-bound closed conformation of DDX3, providing a structural rationale for the enhanced binding affinity observed in the presence of Tat. (e-g) Steered molecular dynamics simulations of TAR unbinding from its docked position in DDX3 cleft in the absence (cyan) and presence (magenta) of Tat. While the pull distance is consistent between the two simulations (e), the peak pull force is substantially higher in the presence of Tat (f) indicating a higher mechanical barrier for dissociating TAR from DDX3. Using WHAM analysis, this barrier is calculated to be ΔΔG ≈ 2.36 kcal/mol (g), which is qualitatively consistent with the 1000x decrease in apparent K_D_ estimated from the indirect ELISA experiments.

To determine whether the HIV-1 transactivator protein, Tat, facilitates this interaction, we next performed an indirect enzyme-linked immunosorbent assay (ELISA) where the apical region of TAR RNA (**Supplementary Information 1**) was surface-immobilised, and DDX3 binding was quantified across a concentration series in the absence and presence of full-length Tat protein. In the absence of Tat, DDX3-TAR binding was weak, yielding an apparent dissociation constant (K_D_) of ∼1 mM (**Figure 1**b). Strikingly, the addition of 1 µM Tat reduced the apparent K_D_ by approximately three orders of magnitude to 0.9 µM, representing a 1,000-fold enhancement in binding affinity. This quantitative result provides direct biophysical support for earlier cell-based studies that have reported that DDX3-TAR association is Tat-dependent (14). Notably, a 10-fold increase in Tat concentration did not significantly further reduce the apparent K_D_ (0.8 µM), nor did pre-incubation of Tat with DDX3 prior to addition to TAR (apparent K_D_ 0.6 µM; *p-value*=0.5264).

To understand if Tat enhances DDX3-TAR affinity through its known effect on conformational remodelling of the TAR RNA structure (26) or via direct stabilisation of the DDX3 protein itself, we performed structural docking of the experimentally determined crystal structures of apo TAR (PDB ID 9DE6) and the TAR-Tat peptide complex (PDB ID 9DE5) (27) into the closed conformation of DDX3 (PDB: 6O5F) (13) (**Figure 1**c,d). When apo TAR was docked into the closed DDX3 conformation (**Figure 1**c), the apical region (nucleotides 26–28, 38, 40, and 41) generated multiple steric clashes with residues 499, 500, 503, 520, and 523 at the DDX3 RecA domain 2 surface and the domain 1-2 interface. Additionally, TAR bulge residue A17 sterically clashed with RecA domain 1 residues. In contrast, the conformational re-organisation induced by Tat in the apical region of TAR, including coaxial stacking of the stem-loops, formation of the U38–A27·U23 base triple, and extrusion of U25 as previously characterised (26), resolves nearly all the steric clashes identified in the apo TAR docking (**Figure 1**d), with the sole exception of a clash between DDX3 residue K452 and TAR nucleotide U25.

Finally, to quantitatively assess the influence of Tat-induced TAR remodelling on the strength of DDX3-TAR interaction, we performed steered molecular dynamics (SMD) simulations (21) for comparing the mechanical unbinding of TAR from DDX3 in the presence and absence of Tat (**Figure 1**e-g and **Supplementary Information 2**). In both simulations, the pull distances evolved along equivalent trajectories (**Figure 1**e), confirming comparable mechanical sampling across the two systems. The pull force profiles likewise followed broadly similar patterns in both conditions (**Figure 1**f). However, the pull force reached its peak value at approximately 200ps in the Tat-free simulation compared to around 250ps in the Tat-containing system. Critically, the magnitude of the peak unbinding force was higher by approximately 300 kJ mol⁻¹ nm⁻¹ (equivalent to 500 pN) in the presence of Tat. Since protein unfolding will typically require a few hundred pN, and there is no substantive denaturation seen in our pull trajectories, the difference in the peak pull force strongly indicates that substantial additional mechanical work is required to dissociate TAR from DDX3 when Tat is bound. Following the peak, the force values in both simulations converge to values around 150 kJ mol⁻¹ nm⁻¹ after about 500ps of pulling.

As SMD is a non-equilibrium simulation, we next extracted uniformly sampled configurations along the pull reaction coordinate and performed umbrella sampling simulation for each configuration to ensure equilibrium sampling across the coordinate space. The resulting trajectories were analysed using the Weighted Histogram Analysis Method (WHAM) to reconstruct the potential of mean force (PMF) and estimate the free energy landscape governing DDX3–TAR dissociation (**Figure 1**g). The calculated free energy change associated with TAR unbinding was 10.19 kcal mol⁻¹ for the Tat-remodelled TAR structure, compared with 7.83 kcal mol⁻¹ for apo TAR. This corresponds to a calculated free energy difference (ΔΔG) of 2.36 kcal mol⁻¹, indicating increased thermodynamic stability of the DDX3–TAR interaction following Tat-induced remodelling of the RNA structure.

### Cryogenic OrbiSIMS-guided modelling of the HIV-1 5’-UTR solution structure reveals dimer-promoting ground state conformation

The HIV-1 5′-UTR has been extensively characterised by chemical probing and NMR methods across multiple viral strains and biological states; however, chemical probing approaches rarely achieve uniform single-nucleotide resolution across the full-length UTR, and NMR studies have largely been confined to isolated structural domains. To integrate these insights within the context of the intact, full-length UTR, we performed cryogenic OrbiSIMS-guided secondary structure modelling of the HIV-1 5′-UTR (**Figure *2***). Cryo-OrbiSIMS provides residue-level resolution of RNA structure and native intramolecular contacts, and its computational integration into RNA folding algorithms has been shown to model native RNA secondary structures with accuracy comparable to established chemical probing methods (22).

**Figure 2:**
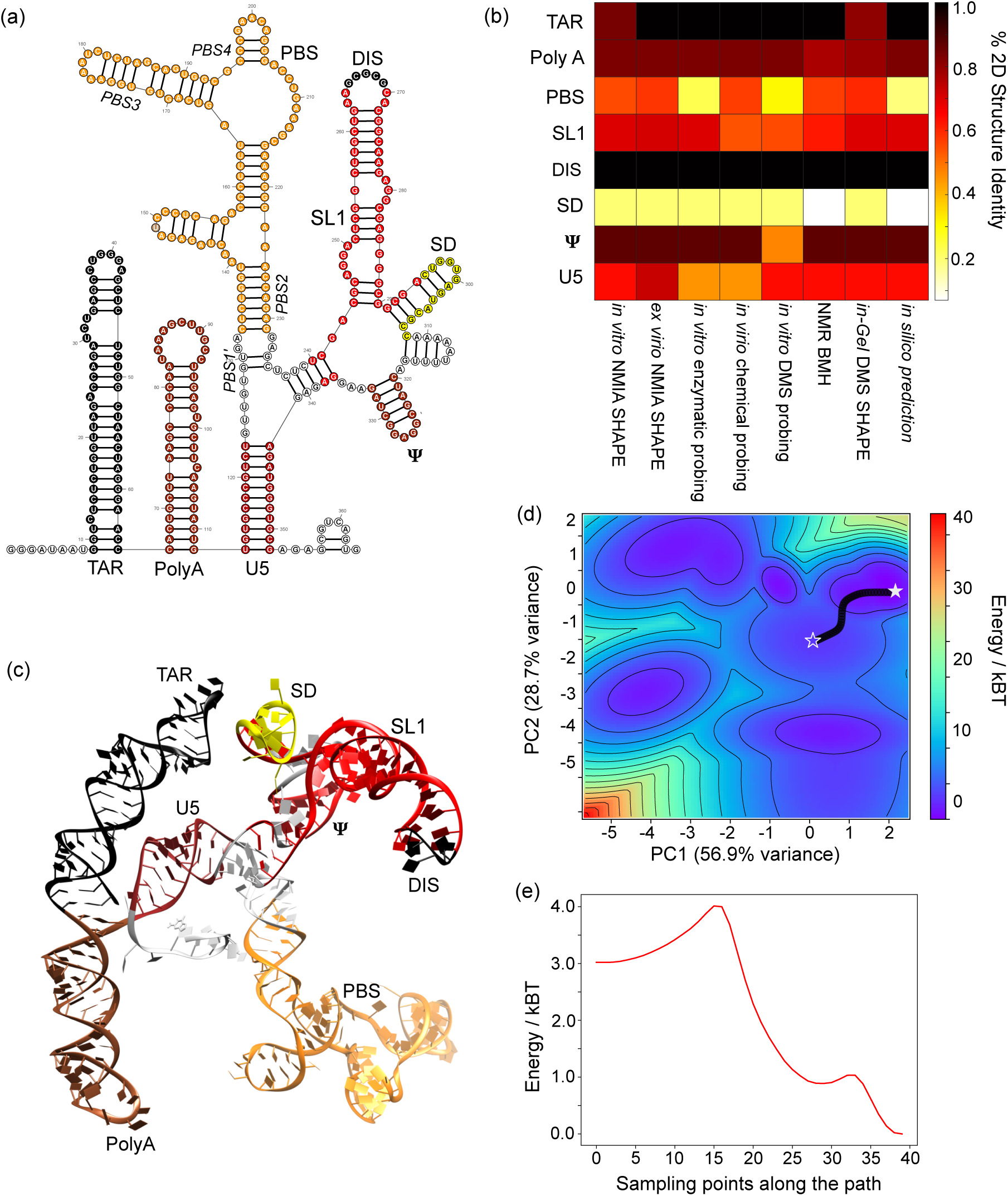
Cryogenic OrbiSIMS guided modelling of HIV-1 5’-UTR structure. (a) At 2D structure level, the cryo-OrbiSIMS model shares a mean 68% structural identity to previously determined 2D structures of this 5’-UTR by chemical probing, enzymatic probing and NMR spectroscopy (b). (c) Similarly, at 3D level, the refined cryo-OrbiSIMS model preserves the local geometry of well-defined and conformationally stable 5’-UTR elements within the context of the full-length RNA. Here, the 3D model output from trRosettaRNA was refined using well-tempered metadynamics in the 9-dimensional RNA Euler angle space (34). (d) Projection of the 9D Euler angle space for HIV-1 5’-UTR along the first two principal components, which collective define more than 85% variance in the metadynamics simulations conformational space. The starting structure is indicated as a star outline and the final refined structure is indicated as filled star on this conformational landscape. Black line denotes the minimal energy transition path between these two conformations and corresponds to a stabilisation of 3 kBT with a transition energy barrier of around 4 kBT (e). In both the 2D and 3D structure representations, individual 5’-UTR motifs are colour coded according to their mean structure identity to chemically probed structures of these motifs as indicated in (b).

The resulting cryo-OrbiSIMS model (**Figure 2**a) shows a median structural identity greater than 68% (calculated using BEAGLE alignment algorithm (28, 29)) when benchmarked against seven previously determined secondary structures of the HIV-1 5′-UTR obtained from distinct HIV-1 strains using orthogonal chemical, enzymatic and NMR probing approaches (**Figure 2**b). For comparison, an unrestrained thermodynamic prediction of the same sequence (**Supplementary Information 3**), yielded a median structural identity of 74% against the same reference structures, indicating broadly comparable global performance between the two approaches.

Critically, at the level of individual structural elements, structural modelling reveals that TAR achieved near perfect structural identity in both the cryo-OrbiSIMS model and the unrestrained prediction across all reference structures, confirming that it represents a thermodynamically dominant fold in solution, which is also robustly captured by sequence-based prediction alone, and serves as internal consistency control for cryo-OrbiSIMS restraints. Similarly, Psi was well-modelled (OrbiSIMS median: 87% identity; unrestrained: 100%), consistent with previous reports that, unlike other structural motifs in the UTR, the Psi element is least affected by BMH and LDI dynamics. In contrast, for the PBS domain and SD element, the two most conformationally heterogeneous regions of the UTR, the cryo-OrbiSIMS model outperformed unrestrained prediction (PBS: 56% vs 44% identity; SD: 20% vs 13%), suggesting that the experimental restraints capture genuine structural information in these dynamic regions that thermodynamic parameterisation alone cannot reliably reproduce. The PBS domain is an inherently complex region with a long internal loop, whose architecture is sensitive to tRNA binding and long-range interactions with SL1 (30), while the SD element is known to adopt multiple mutually exclusive conformations even in the dimeric state of the 5’-UTR (31). Thus, the consistently low absolute identity values for SD in both models likely reflect this intrinsic conformational heterogeneity rather than a methodological limitation per se. For PBS, the upper loop is modelled as combination of the three individual structures determined for this region previously. Notably, the basal helix PBS2 is canonically maintained in the cryo-OrbiSIMS model and connects to a 3-way junction as suggested by Berkhout and co-workers (1), the A-rich sequence is not displayed as an apical hairpin loop, but rather as an internal loop (32) with an additional PBS4 present as indicated by SHAPE probing (33). Similarly, for the lower loop region, we see a combination of both the internal loop with PBS1’ (1, 9) and long-range base-paired structure (33) proposed for this region.

Intriguingly, for SL1, PolyA, and U5, the three elements most critically involved in the BMH to LDI switch, the unrestrained prediction marginally outperformed the cryo-OrbiSIMS model when benchmarked against the reference structures (SL1: 81% vs 66%; PolyA: 100% vs 83%; U5: 87% vs 64%). Consistent with previous solution state studies (30, 31), which have indicated that the LDI conformation likely exists spontaneously in dynamic equilibrium with BMH in solution, the reduced structural identity of the cryo-OrbiSIMS model for these switch elements relative to unrestrained prediction may reflect the capture of this conformational heterogeneity, which static thermodynamic modelling *in silico* is unable to resolve accurately. Thus, the cryo-OrbiSIMS model represents the dimer-promoting BMH (but not exclusively dimeric ground-state) conformation, with a likely residual LDI character detectable in the most conformationally labile regions of the UTR.

Using the cryo-OrbiSIMS model as a structural restraint for three-dimensional folding in trRosettaRNA (25) followed by global refinement through well-tempered metadynamics simulations in the RNA Euler angle space (34), we generated a 3D model of the full-length 5’-UTR **(Figure 2c-e**). Several conserved architectural features are evident in this model and can be directly validated against high-resolution experimental structures determined for individual the 5’-UTR domains. Most strikingly, the TAR and polyA stem-loops adopt a coaxially stacked configuration, with the refined TAR-polyA junction geometry showing remarkable agreement (RMSD = 1.13 Å; **Supplementary Information 4**) with the NMR solution structure of this junction determined in isolation (PDB: 7DD4; (35)). This coaxial arrangement buries the 5′ terminal guanosine within the structural core, rendering it likely inaccessible to solvent-exposed protein contacts, consistent with the dimeric BMH organisation. Beyond the TAR-polyA junction, the individual stem-loop elements TAR, SL1, SD, and Psi are each modelled with high structural precision, with RMSDs of 4–6 Å (**Supplementary Information 4)** relative to their respective high-resolution reference structures determined by X-ray crystallography or solution NMR (27, 36–38). Collectively, these comparisons demonstrate that the cryo-OrbiSIMS-guided 3D modelling pipeline faithfully reproduces the local geometry of well-defined, conformationally stable 5’-UTR elements within the context of the full-length RNA.

The 3D model also provides structural insight into the more conformationally dynamic regions of the UTR. For the PBS region, the low 3D agreement (RMSD 43 Å) with the isolated solution structure (PDB ID 7LVA (39)) is commensurate with the reduced secondary structure identity observed for this element in the cryo-OrbiSIMS 2D model (median 56%; **Figure 2b**) and also consistent with the known conformational heterogeneity of the PBS domain (1, 9, 32, 33) and its sensitivity to remodelling by tertiary contacts from viral and host factors (40–42). For the minimal core packaging signal involving SL1, Psi, and U5, the deviation (RMSD 68 Å) from the reference in PDB ID 2N1Q (31) is likely attributed to two confounding factors: first due to the conformational heterogeneity of the SL1 and U5 regions due to BMH – LDI equilibrium, and second due to the reference structure not being a natively folded region but a truncated and synthetic construct derived from the wildtype 5’-UTR sequence.

Taken together, the structural precision at both 2D and 3D structure levels achieved for the stable, well-defined elements of the 5’-UTR and the interpretable deviations observed for its most conformationally dynamic regions collectively demonstrate that the cryo-OrbiSIMS-guided structure modelling pipeline produces a physically realistic and globally coherent structural model of the intact HIV-1 5′-UTR that captures not only the conserved architectural core but also the inherent conformational complexity that underlies the regulatory versatility of this remarkable RNA.

### DDX3 remodels the HIV-1 5’-UTR into a novel conformation distinct from previously characterised canonical states

Having established the framework for cryo-OrbiSIMS structure modelling for apo HIV-1 5′-UTR, we next determined the secondary and tertiary structure of the 5’-UTR in complex with DDX3 and Tat using the same cryo-OrbiSIMS pipeline as described above (**Figure 3**a-c).

**Figure 3:**
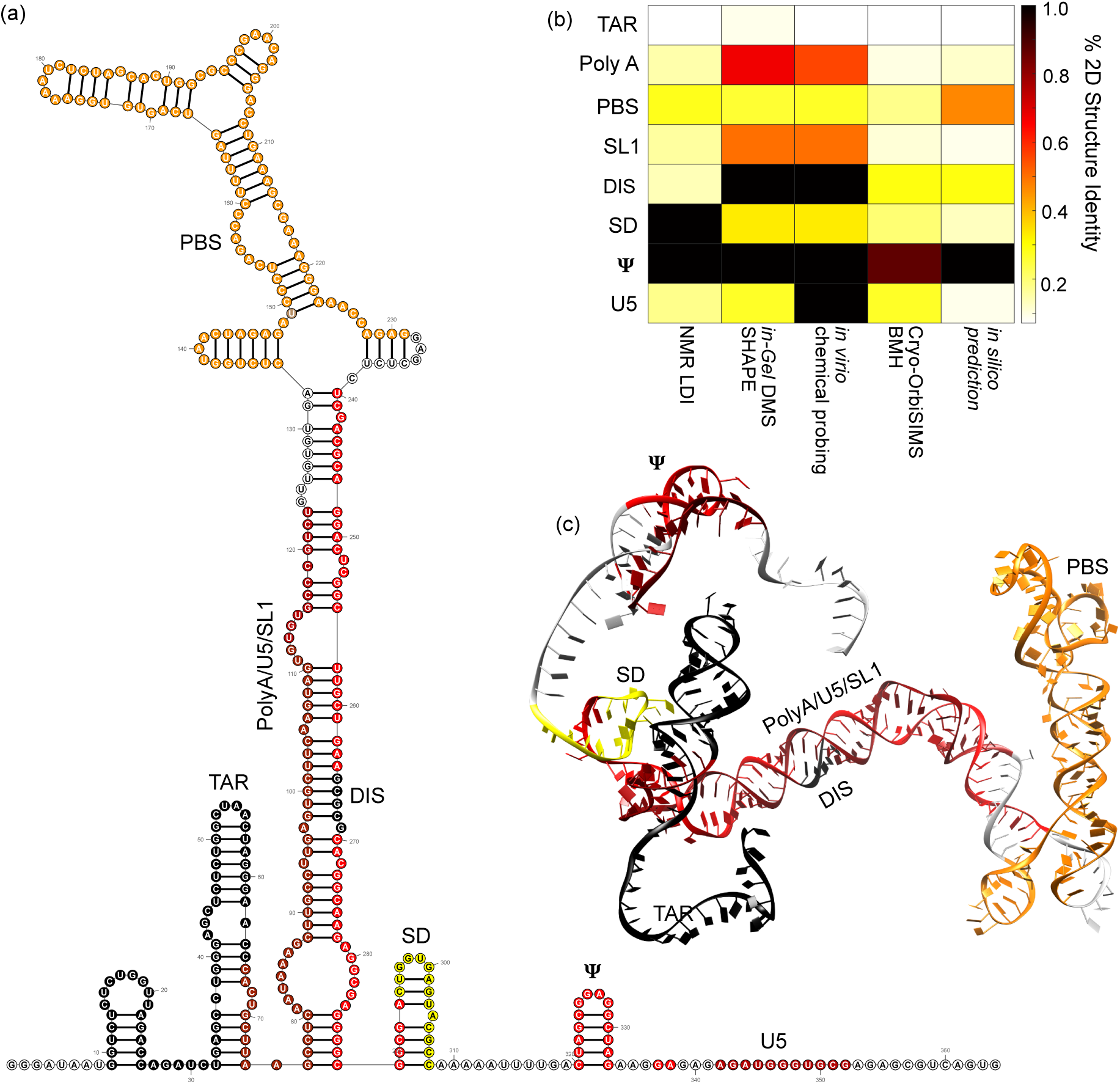
Cryogenic OrbiSIMS guided analysis of DDX3 remodelling of HIV-1 5’-UTR structure. (a) 2D structure of the DDX3-remodelled 5’-UTR has a low global median identity with the translation competent LDI state proposed for the 5’-UTR (b), even though the SL1/DIS, PolyA and U5 elements adopt an LDI-like rearrangement in the remodelled state. (c) 3D modelling reveals the lower TAR stem loop is completely unwound in the remodelled state possibly exposing the 5’ cap for engagement with translation initiation factors. In both the 2D and 3D structure representations, individual 5’-UTR motifs are colour coded according to their mean structure identity to chemically probed structures of these motifs in the apo / BMH conformation as indicated in Figure 2b.

**Figure 4:**
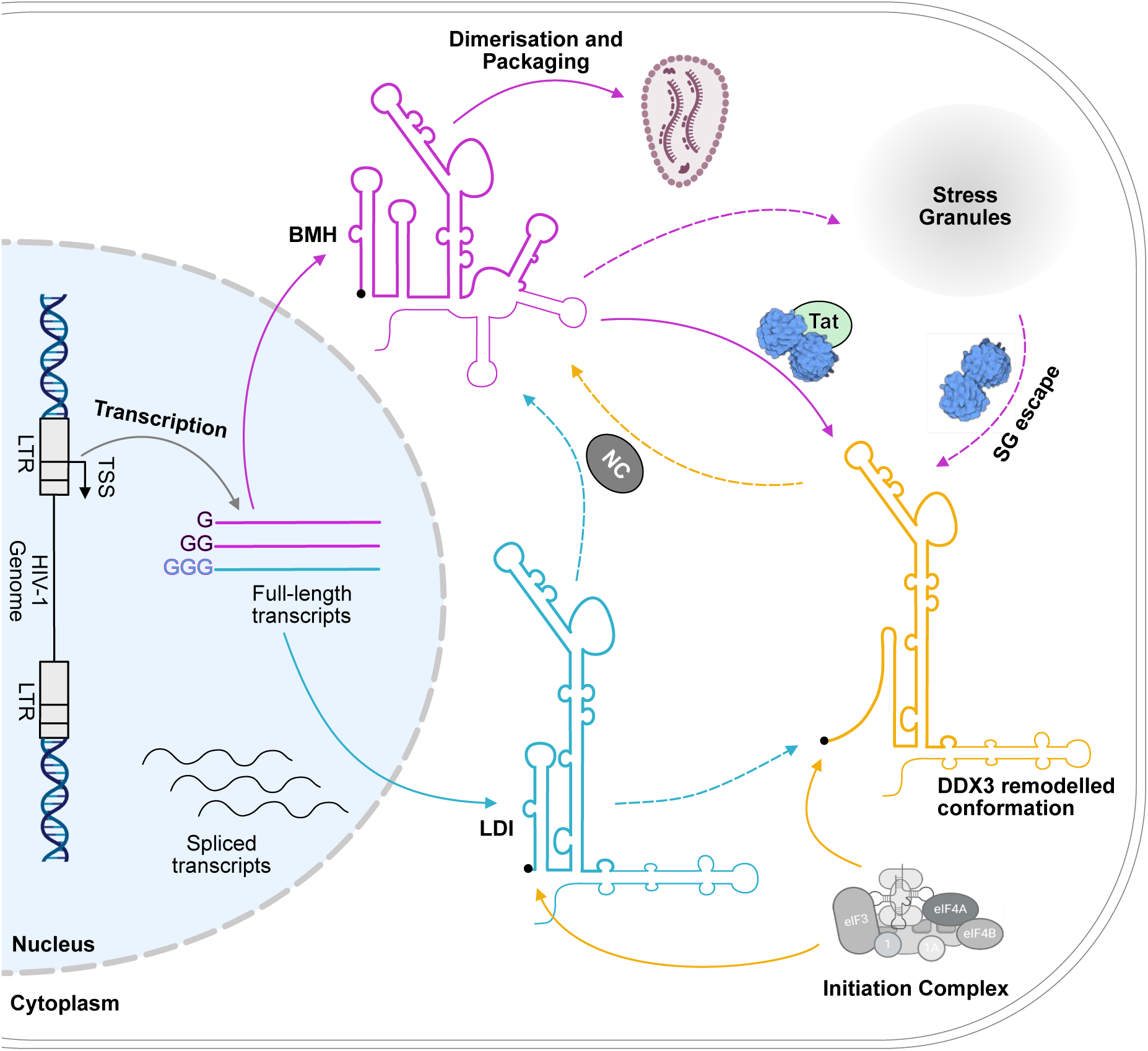
Proposed model for structure-based regulation of HIV-1 translation and packaging. Transcription start site heterogeneity leads to production of full-length HIV transcripts that can have 1,2 or 3 guanosines at the 5’ end. 1G/2G transcripts (magenta) primarily adopt a dimerisation competent BMH conformation that is also amenable for packaging. However, in this conformation, the 5’ cap (black filled circle) is sequestered with TAR hairpin and not accessible to ribosomal loading. Cellular DDX3 (blue surface representation) is recruited to unwind TAR and expose he cap. HIV-1 Tat acts a chaperone to remodel TAR and increase DDX3 engagement specificity by 3 logfold. Due to the unwinding (orange), the cap is now exposed for assembly of the initiation complex (grey). However, the DDX3-guided remodelling is not limited to the TAR stem-loop, the polyA/U5/SL1 riboswitch elements also undergo conformational change (orange) and the 5’-UTR structure now resembles the translation-competent LDI-like conformation (cyan) that has been proposed for 3G transcripts. The reverse change of LDI to BMH or DDX3-remodelled to BMH (broken arrows) could be accomplished by HIV-1 NC which has been previously characterised to drive this conformational switch. Beyond full-length transcripts, DDX3 remodelling may be essential for stress granule escape (broken magenta arrows) of the highly structured BMH conformation and also for transcription initiation of the HIV spliced transcripts that would likely retain the structured motifs (TAR, polyA and PBS) upstream of the splice donor 1 (SD) site (indicated as thicker lines in both BMH and LDI conformations).

DDX3-remodelled 5’-UTR was benchmarked against the apo cryo-OrbiSIMS model (**Figure 2**a), an unrestrained thermodynamic prediction, and three independently determined monomeric LDI structures proposed for the 5’-UTR spanning distinct experimental methodologies and biological contexts: the solution NMR structure of the NL4-3 (31), in-gel DMS-SHAPE probing of the NL4-3 3G variant (30), and *in virio* Me_2_SO_4_ chemical probing of HXB2neo variant (4). Across all five references, the DDX3-remodelled 5’-UTR showed a modest 40.6% average global structure identity (calculated using BEAGLE alignment algorithm (28, 29)), with the lowest being 26% with the apo cryo-OrbiSIMS and still only about 55% structural identity with the chemically probed LDI structures (**Figure 3**b) (4, 30). Compared to the solution NMR structure proposed for the LDI (43), this higher identity with the chemically probed structure is driven by motifs involved in BMH-LDI switch, namely DIS, SL1 and PolyA. DIS in our DDX3-remodelled 5’-UTR shows perfect structural identity to chemically probed LDI structures (4, 30), indicating that the DIS palindrome adopts a dimerisation incompetent configuration in the DDX3-remodelled state, likely compartmentalising the 5’-UTR for translation initiation rather than packaging. Similarly, SL1 and PolyA have a significantly higher identity (50% and 61.5% respectively) to the chemically probed LDI structures (4, 30) compared to only ∼15% with the solution NMR structure proposed for LDI state. Conversely, SD shows perfect identity with solution NMR LDI structure, but low identity (33%) with the chemically probed ones. Strikingly, U5 shares low identity with all reference structures, except with the *in virio* chemically probed LDI state, even though it is explicitly resolved in both the other remaining structural studies (30, 31).

Strikingly, TAR is the single element that deviates dramatically and universally from all reference structures, achieving a structural identity of just 7% across all five comparators. Although all the three existing LDI models are internally inconsistent with each other (**Supplementary Information 5**), hinting at LDI not being a single well-defined structure but rather a loosely defined conformational family, they all maintain TAR as an intact stem-loop in the monomeric state. Thus, the near-zero structural identity of the DDX3-remodelled TAR cannot be attributed to an LDI-like reorganisation, but instead reflects a genuinely novel structural rearrangement. Direct inspection of the cryo-OrbiSIMS 2D contact map reveals that the TAR stem undergoes local unwinding in the DDX3-remodelled state, which is also propagated in the trRosettaRNA 3D model as a complete unfolding of the TAR hairpin (**Figure 3**c). This is consistent with the known helicase activity of DDX3 and with previous biochemical evidence that DDX3-dependent translation of HIV-1 mRNA requires TAR stem-loop (15). Taken together, the motif-level comparison across three independent LDI references reveals that the DDX3-remodelled 5’-UTR is not simply a classical LDI conformation, but rather a distinct structural state that combines LDI-like reorganisation of the switch elements with local unwinding of the TAR stem.

To understand if like the BMH-LDI equilibrium in 1G/2G transcripts (3, 8, 9), the DDX3-remodelled conformation is also sampled by the apo 5’-UTR in solution, we performed non-negative least squares (NNLS) deconvolution of the cryo-OrbiSIMS data. Deconvolution of the apo 5’-UTR dataset using the DDX3-remodelled structural signature as a basis vector revealed that approximately 27% of the apo 5’-UTR population spontaneously adopts the DDX3-remodelled conformation, even in the absence of the DDX3 protein. Reciprocally, deconvolution of the DDX3-remodelled dataset using the apo structural signature as a basis vector showed that only ∼10% of molecules retained the apo 5’-UTR conformation, with ∼90% adopting the DDX3-remodelled state. Looking at contribution of individual motifs, remodelled SD and U5 are significantly enriched in the DDX3-like apo populations (z-score > 0.1) whereas DIS is significantly depleted (z-score < -0.1), indicating that SD and U5 elements are the earliest or most spontaneous features of the translation-competent conformation freeing the AUG for ribosomal binding, whereas DIS is yet unlikely to be base-paired with U5 as expected.

## DISCUSSIONS

Using the structural and biochemical data presented here and integrating it with the existing literature on HIV-1 5’-UTR conformational dynamics, we propose the following mechanistic model for DDX3-dependent translational control of HIV-1 mRNA.

Upon transcription, the HIV-1 full-length genomic RNA is produced as a heterogeneous population of transcripts distinguished by their transcriptional start site: 1G/2G transcripts, which initiate with a single or two guanosines, preferentially adopt the dimerisation-competent BMH conformation and are selectively packaged into progeny virions, while 3G transcripts, initiating with three guanosines, are proposed to adopt LDI conformation more permissive for translation. Even though the LDI structure is more thermodynamically stable compared to the BMH state (44), our cryo-OrbiSIMS analysis of the full-length 5′-UTR is consistent with other *in vitro* and *in virio* studies which show that the BMH conformation represents the predominant ground state in solution (4, 30, 33, 43), with the 5′ terminal guanosine buried within the coaxially stacked TAR-polyA structural core and rendered inaccessible to the translation machinery. In this state, the structured TAR stem-loop presents a direct steric impediment to ribosome scanning and 48S pre-initiation complex assembly.

DDX3 helicase activity is required to overcome this structural barrier. However, because DDX3 is a promiscuous RNA helicase with weak intrinsic affinity for TAR, direct DDX3-mediated unwinding of the intact TAR stem-loop is inefficient in isolation. Tat resolves this specificity problem by binding the TAR apical loop and inducing a well-defined conformational remodelling of the trinucleotide bulge and apical stem, which primes the TAR motif for DDX3 engagement with approximately 1,000-fold enhanced affinity, as directly quantified by our ELISA-based binding measurements and corroborated by structural docking and steered molecular dynamics simulations. Once recruited to TAR in a Tat-dependent manner, DDX3 unwinds the TAR stem locally, exposing the 5′ cap for recognition by the eIF4F complex and enabling cap-dependent translation initiation. Critically, this is not an isolated local event, TAR unwinding by DDX3 triggers extensive global remodelling of the UTR, in which PolyA, SL1, and U5 engage in long-range base-pairing interactions that sequester the DIS signal. This DDX3-remodelled conformation is a previously uncharacterised structural state that combines LDI-like reorganisation of the switch elements with unprecedented local TAR unwinding, a configuration uniquely suited to support cap-dependent translation initiation. The resulting translation-competent conformation is also structurally incompatible with dimerisation and packaging, establishing a direct structural decoupling between these two fates of the viral transcript.

The translation-competent 5′-UTR conformation, with its sequestered DIS, is incompatible with NC/Gag-mediated dimerisation and packaging, which requires an exposed DIS palindrome loop. The NC domain of Gag, a well-characterised RNA chaperone known to facilitate the LDI-to-BMH conformational switch in vitro and promote DIS-dependent dimerisation (45), therefore represents the most likely candidate for the reverse remodelling factor that restores the packaging-competent BMH conformation following translational activity. In this model, the competing activities of DDX3 and NC/Gag constitute a molecular switch that dynamically partitions the genomic RNA population between translation and packaging fates. This switch is likely subject to temporal regulation during infection - as Gag accumulates to late-stage concentrations, its well-documented ability to inhibit translation of the genomic RNA (46) would further bias the equilibrium away from the translation-competent state, coupling the rise in Gag levels to a coordinated shift towards genome dimerisation and packaging. Alternatively, given that the BMH conformation represents the thermodynamic ground state of the 5’-UTR (∼73% in the apo ensemble), reversion may occur passively upon dissociation of translating ribosomes and DDX3, without requiring active chaperone-mediated remodelling, a distinction that future kinetic experiments will need to address.

DDX3, is a human DEAD-box RNA helicase. It comprises of two RecA-like domains joined by a flexible linker allowing the domains to change relative orientations (**Supplementary Information 1d**), which is critical for their RNA unwinding function. In its RNA free state, DDX3X adopts an open conformation where the two RecA-like domains (D1 and D2) tumble independently (47) and upon RNA binding, it transitions to a well-defined closed conformation where D1 and D2 come together to bind ssRNA substrate in a bipartite manner. TAR is not an ideal A-form helix; its 23-base-pair stem is interrupted by three internal bulges (**Supplementary Information 1c**), and apo TAR is an inherently dynamic molecule in which the apical stem-loop and trinucleotide bulge sample a broad conformational ensemble in solution (19, 48, 49). Tat induces a well characterised remodelling in this apical region, which consists of coaxial stacking of the individual TAR stem-loops and formation of U38-A27·U23 base-triple (26) with flipping out of U25. Thus, comparison between apo and Tat-bound TAR docking (**Figure 1**c-d) suggests that for binding to free TAR, DDX3 is likely unable to transition into the stable closed-state conformation required for productive RNA engagement, whereas the structural rearrangements induced by Tat generate a TAR architecture that is more readily accommodated within the RNA-binding cleft. Taken together, these findings suggest Tat functions not as a protein bridge between DDX3 and TAR, but rather as a structural chaperone that locks TAR into a conformation permissive for stable DDX3 binding, which is consistent with the marked increase in DDX3-TAR binding affinity in the presence of Tat observed in the ELISA-based measurements (**Figure 1**b). Although the ΔΔG calculated in the steered molecular dynamics simulations corresponds to a smaller energetic effect than would be predicted from the ∼1000-fold enhancement in apparent binding affinity measured by indirect ELISA (Figure 1b), it is qualitatively consistent and supports a mechanism in which Tat-mediated conformational remodelling of TAR enhances its thermodynamic compatibility with the RNA-binding closed conformation of DDX3 seen in the structural docking analysis (**Figure 1**c-d). However, definitive validation of this model will require high-resolution structural characterisation of the intact DDX3-Tat-TAR ternary complex.

The helicase activity of DDX3 is driven by its higher binding affinity for single-stranded RNA compared to double-stranded elements. This preferential binding triggers DDX3 conformational change from open to closed state and distorts and bends the RNA substrate backbone leading to destabilisation of RNA base pairing (47). ATP hydrolysis triggers the switch back to the open state and release of RNA and ADP/Pi. Thus, ATP hydrolysis is required for DDX3 recycling, not for the unwinding reaction itself (50). Consistent with this mechanism, we observed in a FRET-based helicase assay that DDX3 unwinding activity was independent of ATP or the non-hydrolysable analogue AMP-PNP, but was concentration-dependent, requiring micromolar DDX3 to unwind a 22-mer RNA duplex (**Supplementary Information 6**). Informed by these FRET and ELISA results, and consistent with the ATP-independent nature of DDX3 unwinding, cryo-OrbiSIMS experiments were conducted at 100 nM 5′-UTR, 1 µM DDX3 and 1 µM Tat without addition of ATP or AMP-PNP.

The dominant conformation adopted by the HIV 5’-UTR is known to be dictated by the number of Gs at the 5’ end of the TAR element. 1G/2G transcripts predominantly adopt a dimerization and packaging competent conformation and the 3G transcripts fold into a translation competent monomeric structure. To remove this inherent bias on the conformational fate of the molecule, we introduced an seven nucleotide leader at the 5’ end of the UTR (2G transcript). This leader has previously been shown to enhance transcription efficiency of in vitro reactions by T7 RNA polymerase and in our previous work has been shown to not interfere with the folding preference of the transcript. Even with the leader present, as internal consistency, we see that the apo transcript dominantly adopts the canonical structure in solution (validated against previously determined conformations of the UTR using in vitro and in vivo chemical probing).

Non-negative least squares-based deconvolution of the cryo-OrbiSIMS data reveals that the DDX3-remodelled conformation is thermodynamically accessible to the apo 5’-UTR and is spontaneously sampled by approximately one quarter of molecules in solution. Motif-level analysis of the spontaneously sampled minority population reveals that SD and U5 remodelling is relatively enriched in the apo 5’-UTR samples, while DIS reorganisation into the DDX3-remodelled geometry is depleted. This suggests a partially pre-organised pathway in which some structural transitions are more thermodynamically accessible spontaneously compared to others.

DDX3 binding shifts this equilibrium, driving majority of the 5’-UTR population into the translation-competent state. Whether this population shift occurs through conformational selection, whereby DDX3 preferentially binds and stabilises the pre-existing remodelled population, or through induced-fit remodelling of the majority BMH conformation, or through a combination of both mechanisms, cannot be resolved from the present structural data alone. Distinguishing between these mechanisms will require kinetic approaches such as single-molecule FRET, and represents an important direction for future investigation. Further, due to the global Jaccard similarity of 1.9% between the cryo-OrbiSIMS guided apo and DDX3 remodelled structures, every helix in apo 5’-UTR structure needs to melt to form nearly entirely new helices in DDX3-remodelled state. Hence, even though the population deconvolution of ∼70:30 suggests that the apo conformation is only moderately stabilised in solution (ΔG≈−2.1kJ mol^−1^) compared to the DDX3-remodelled state, it is likely that the transition energy barrier between the two conformations is very high to simulate using classical or enhanced sampling molecular dynamics simulations within the limits of computational power and timescales.

Upstream of the BMH-LDI equilibrium, the 5’-UTR is also proposed to form a thermodynamically labile dimer through kissing loop (KL) interactions between DIS sequences and a thermodynamically stable extended duplex (EXT) (51–53), promoted in part by the intrinsic RNA chaperone activity of the NC protein (54). A recent study identified DDX3 as a counteracting factor capable of ATP-dependent destabilisation of these stable dimeric conformations, including EXT dimers (53). Time-resolved chemical probing further revealed that DDX3-mediated dimer dissociation proceeds through transient conformational intermediates characterised by dynamic rearrangements of the PBS, DIS, Psi and AUG/U5 regions, consistent with progressive remodelling of the 5′-UTR rather than a simple two-state dimer-to-monomer transition (53). Notably, DDX3 also produced specific footprinting signatures within the PBS loop and around the AUG start codon, an unexpected observation for a DEAD-box helicase generally considered to exhibit limited substrate specificity (47). In contrast, nucleotides within TAR displayed little change in reactivity during DDX3-mediated dimer remodelling, suggesting that TAR is not a primary target of DDX3 in the context of dimer dissociation (53). The DDX3/Tat-remodelled state observed in the present study therefore appears to represent a distinct stage of 5′-UTR structural regulation. One possibility is that Tat recruitment localises or constrains DDX3 activity to the TAR region, promoting local unwinding and propagating long-range structural rearrangements throughout the leader. Under this model, the translation-competent monomeric state identified in our study may correspond to a previously unresolved intermediate within the broader DDX3 remodelling pathway, while remaining structurally distinct from the dimeric conformations and dimer-dissociation intermediates characterised by Chamond et al. (53).

Beyond the full-length genomic transcripts, singly and multiply spliced HIV-1 mRNAs retain 5’-UTR features upstream of splice donor site 1 (SD), including TAR. Therefore, they are likely similarly subject to the translational barrier imposed by the structured 5′ end. DDX3-mediated TAR remodelling may hence represent a universally required step for efficient translation across all classes of HIV-1 transcripts, not a regulatory mechanism specific to the 1G/2G/3G full-length genomic RNA. Further, under conditions of cellular stress, when cap-dependent translation is globally suppressed, 1G transcripts being more extensively structured and dimerisation-prone, are preferentially sequestered within SGs (55). DDX3, which is recruited to SGs (56) and has been shown to disrupt RNA-RNA interactions to facilitate SG escape (57), may be available to act on the sequestered 1G 5’-UTR to unwind TAR and remodel the 5’-UTR into the translation-competent conformation, thereby releasing the transcript into the cytoplasm for translation. This pro-viral function of DDX3 is particularly critical for 1G/2G transcripts, whose structural stability and dimerisation propensity make them the most vulnerable to SG-mediated translational suppression.

Taken together, we propose that DDX3-mediated remodelling of the HIV-1 5′-UTR is not a mechanism specific to the 1G versus 3G translational regulation axis, but rather represents a universally required step for overcoming the intrinsic translational barrier imposed by the structured 5′-UTR across all classes of HIV-1 transcripts. The dynamic equilibrium between the dimerisation-competent BMH, translation-competent LDI, and DDX3-remodelled 5’-UTR conformations, regulated by the competing activities of DDX3 and NC, constitutes a multi-layered structural riboswitch that integrates viral transcription, translation, and packaging into a unified regulatory framework. Future structural studies employing single-molecule FRET and quantitative imaging of transcript dynamics within stress granules will be essential to resolve the kinetic parameters governing these conformational transitions and to fully elucidate the regulatory logic of this remarkable RNA machine.

## DATA AVAILABILITY

The raw cryo-OrbiSIMS data generated in this study can be made available upon request from the corresponding author. All processed data supporting the findings of this study is provided within the main text and supplementary information. The following Protein Data Bank entries were used to perform the structural docking, simulations and benchmarking of the cryo-OrbiSIMS modelled 3D structures (where relevant): 1ANR, 6MCE, 6O5F, 9DE5, 9DE6, 7DD4, 7LVA and 2N1Q. Custom scripts written for MATLAB 2021a were used to perform all the data analysis. These script files along with a comprehensive code documentation file that enlists the system requirements, installation instructions, step-by-step instructions for running the scripts and explanations of file formats and functionalities, and a sample dataset for users to test and understand the code’s functionality are available on GitHub repository https://github.com/BorkarLab/OrbiSIMS_RNA_analysis/tree/RNA_published60 with https://doi.org/10.5281/zenodo.10960751.

## SUPPLEMENTARY DATA STATEMENT

Additional figures, tables and data supporting the main text results are provided as Supplementary Information 1 to 6.

## ACKNOWLEDGEMENTS

The authors would like to thank Professor Matthias Geyer, University of Bonn, Germany for the heterologous expression construct used for HIV-1 Tat protein and the members of his team for their advice and help regarding purification of this protein; thank Late Professor Tom Steitz, Yale University USA and members of his team for advice on expression and purification of the DDX3 protein and Dr Anna Kotowska and members of the OrbiSIMS facility, Nanoscale and Microscale Research Centre, University of Nottingham for performing the OrbiSIMS sample data collection.

## AUTHOR CONTRIBUTIONS STATEMENT

SW prepared the protein samples and conducted the biochemical and biophysical experiments for DDX3 and Tat binding to TAR; IL performed the EMSA; SW and HA performed the simulations; AC, EG and DTKL prepared the RNA samples for downstream analysis; AC and ANB performed the OrbiSIMS experiments; SW and ANB performed all the data analysis; ANB supervised SW, AC, EG, HA and DTKL; ANB wrote the manuscript with inputs from all authors.

