## Supplementary Information for "Tat-dependent DDX3 recruitment drives global structural remodelling of the HIV-1 5’-UTR"

*Corresponding author

Email: a.n.borkar@liverpool.ac.uk

**Supplementary Information 1:** Schematic representations of the conformational states and domain architectures of HIV-1 5’ UTR, TAR RNA element, human DDX3X protein and HIV-1 Tat protein.

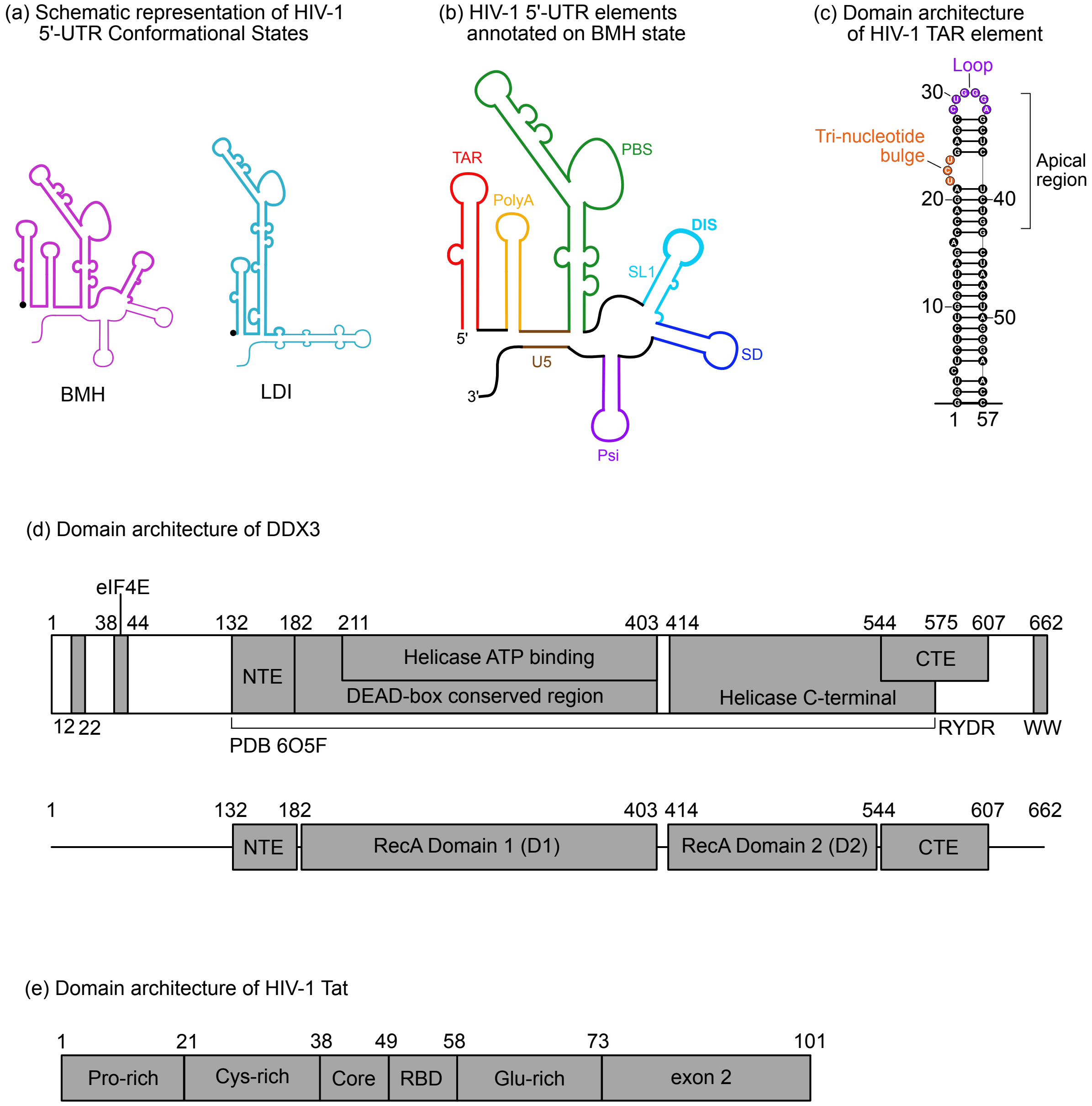

**Supplementary Information 2:** Overlayed snapshots from steered molecular dynamics simulations of TAR unbinding from DDX3 in the absence (a) and presence (b) of Tat. TAR RNA is rendered in ladder representation; the Tat peptide is shown in ribbon representation; the DDX3 dimer is depicted as a molecular surface with chain A coloured white and chain B grey. RecA domains 1 (D1) and 2 (D2) are labelled for both chains. Apo TAR is coloured cyan, the Tat-bound TAR magenta. Three snapshots are shown: starting conformation at 0ps, a mid-point at 500ps and the simulation end-point at 1000ps by when the TAR molecule has completely disassociated from DDX3 in both scenarios. Because of the different directions of pull for apo vs Tat-bound TAR, the depicted configurations of DDX3 are not in the same orientation.

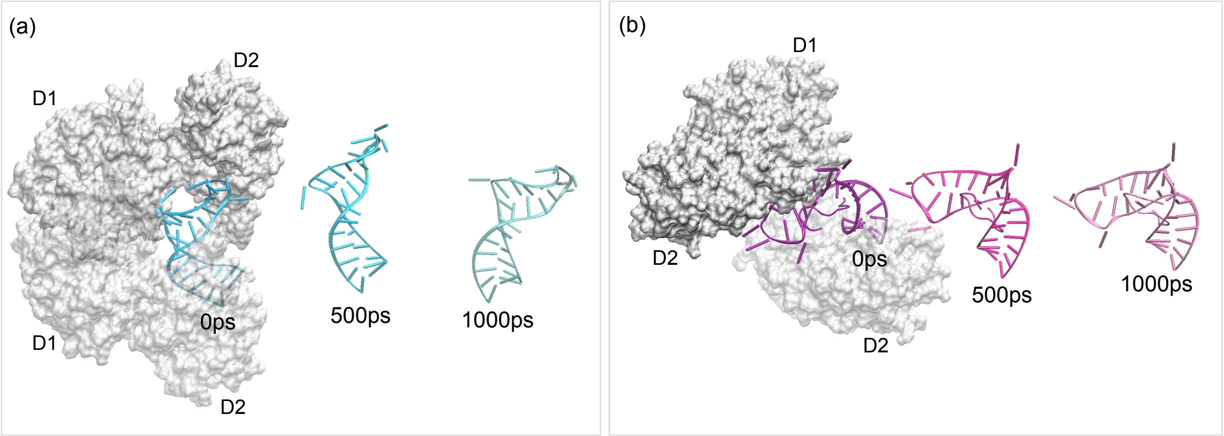

**Supplementary Information 3:** Percentage structure identity of *in silico* predicted (RNAStructure Fold algorithm (Bellaousov et al., 2013)) 2D structure of full-length HIV-1 UTR with seven structures previously determined with chemical and enzymatic probing methods plus NMR approaches (see main text for details).

| | In vitro NMIA SHAPE | Ex virio NMIA SHAPE | In vitro enzymatic probing | In virio chemical probing | In vitro DMS probing | NMR BMH | In-Gel DMS SHAOE | median value (motifs) |
|---|---|---|---|---|---|---|---|---|
| TAR | 0.86 | 1 | 1 | 1 | 1 | 1 | 0.81 | 1 |
| PolyA | 1 | 1 | 1 | 1 | 1 | 0.94 | 0.96 | 1 |
| PBS | 0.33 | 0.47 | 0.84 | 0.48 | 0.4 | 0.48 | 0.23 | 0.44 |
| SL1 | 0.88 | 0.86 | 0.77 | 0.62 | 0.61 | 0.88 | 0.84 | 0.81 |
| DIS | 1 | 1 | 1 | 1 | 1 | 1 | 1 | 1 |
| SD | 0.13 | 0.13 | 0.13 | 0.13 | 0.13 | 0.27 | 0.13 | 0.13 |
| Psi | 1 | 1 | 1 | 1 | 0.47 | 1 | 1 | 1 |
| U5 | 1 | 0.73 | 0.09 | 0.09 | 1 | 1 | 1 | 0.87 |
| Global Average | 0.77 | 0.77 | 0.73 | 0.67 | 0.70 | 0.82 | 0.75 | 0.74 |

**Supplementary Information 4:** Comparison of the cryo-OrbiSIMS determined 3D model of the full-length HIV-1 5′ UTR with previously determined high-resolution structures (x-ray crystallography or NMR spectroscopy) of the individual motifs in the UTR. All RNAs are rendered in the ribbon representation. The cryo-OrbiSIMS model is coloured white, while the reference structures from PDB are coloured according to the scheme in main text Figure 2.

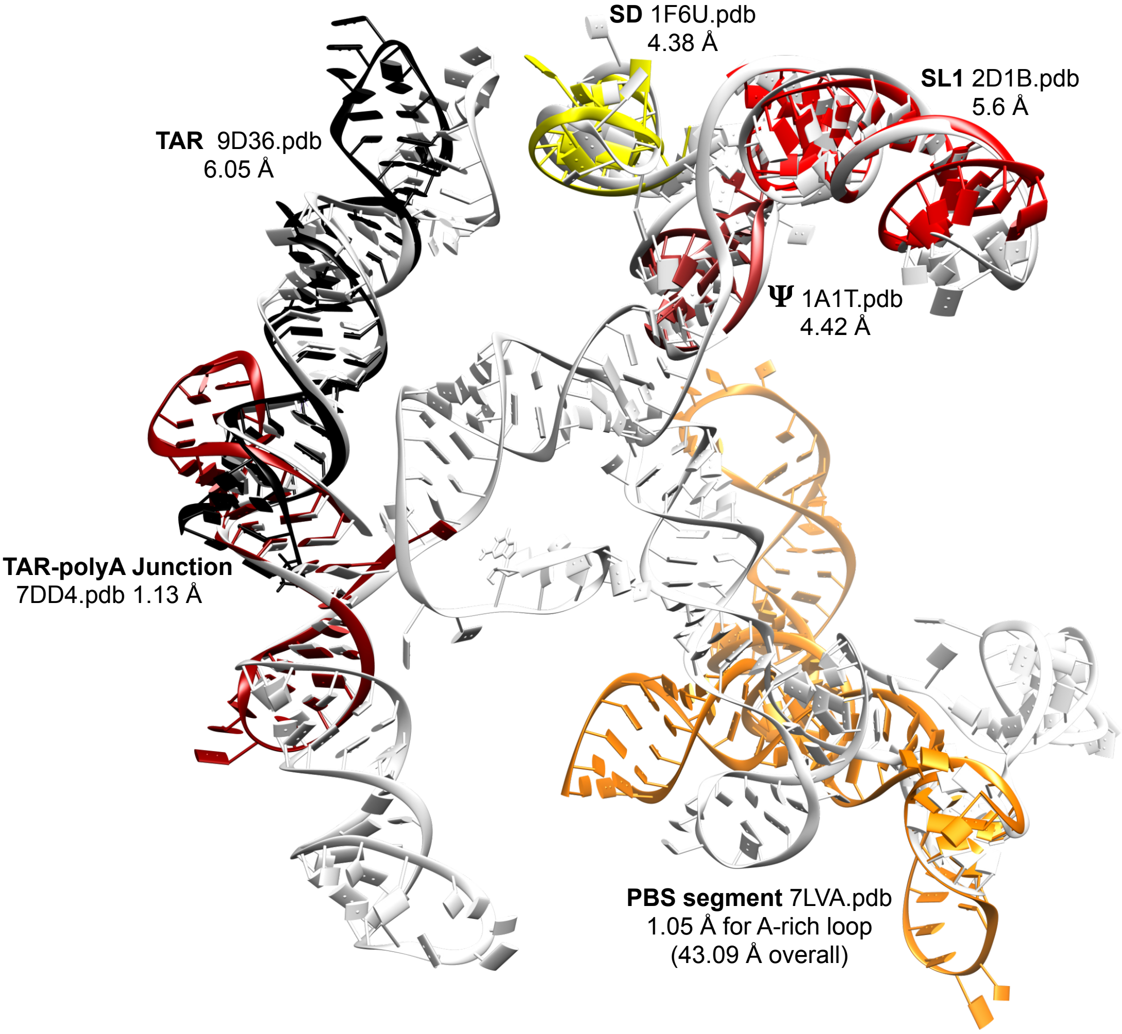

**Supplementary Information 5:** Percent structure identity of the LDI state structure proposed for HIV-1 5’ UTR using solution NMR (Keane & Summers, 2016), in-gel DMS based SHAPE (Ye et al., 2022) or in virio $Me_2SO_4$ based chemical probing analysis (Paillart et al., 2004). The motifs involved in BMH-LDI switch are shaded in light orange. The analysis reveals that, compared to the consistent BMH state structures determined in the literature, all the proposed LDI states are inconsistent with each other, hinting that LDI is likely not a well-defined state but a loosely defined conformational ensemble. For example, for the elements involved in BMH-LDI switch, while the chemical probing structures are significantly in better agreement with each other than with the solution NMR structure for PolyA and DIS, the pairwise structural identity for SL1 and U5 are consistently poor even though they are explicitly resolved in the individual structural studies. Similarly contrasting trends are observed for known dynamic elements PBS shows high structural identity amongst the proposed structures, whereas SD does not. TAR and Psi are the only consistently reproduced stem loops across all three analyses.

| | NMR v/s in-Gel SHAPE | NMR v/s in-virio probing | in-Gel SHAPE v/s in virio probing |
|---|---|---|---|
| TAR | 89 | 100 | 89 |
| PolyA | 15 | 15 | 65 |
| PBS | 75 | 85 | 62 |
| SL1 | 23 | 9 | 38 |
| DIS | 14 | 14 | 100 |
| SD | 33 | 33 | 40 |
| Psi | 100 | 100 | 100 |
| U5 | 55 | 18 | 27 |

**Supplementary Information *6*:** FRET helicase assay of DDX3 unwinding of a 22-mer dsRNA in the presence and absence of ATP and AMP-PNP (see main text Materials and Methods for details). The mean percentage change in fluorescence from three repeats is plotted and the error bars indicate standard error of mean from the three repeats. ATP and AMP-PNP were used at a final concentration of 2 mM. No significant difference in fluorescence signal was observed between 0.01 and 0.1 µM DDX3, or between 1 and 10 µM DDX3. A significant change occurred between the 0.1 and 1 µM conditions, as indicated by non-overlapping error bars. Unwinding required micromolar DDX3 concentrations, with no further change in fluorescence beyond 1 µM, indicating that a molar excess of DDX3 over RNA is necessary for duplex unwinding. Addition of 2 mM ATP or AMP-PNP had no effect on DDX3 unwinding activity at any concentration tested.

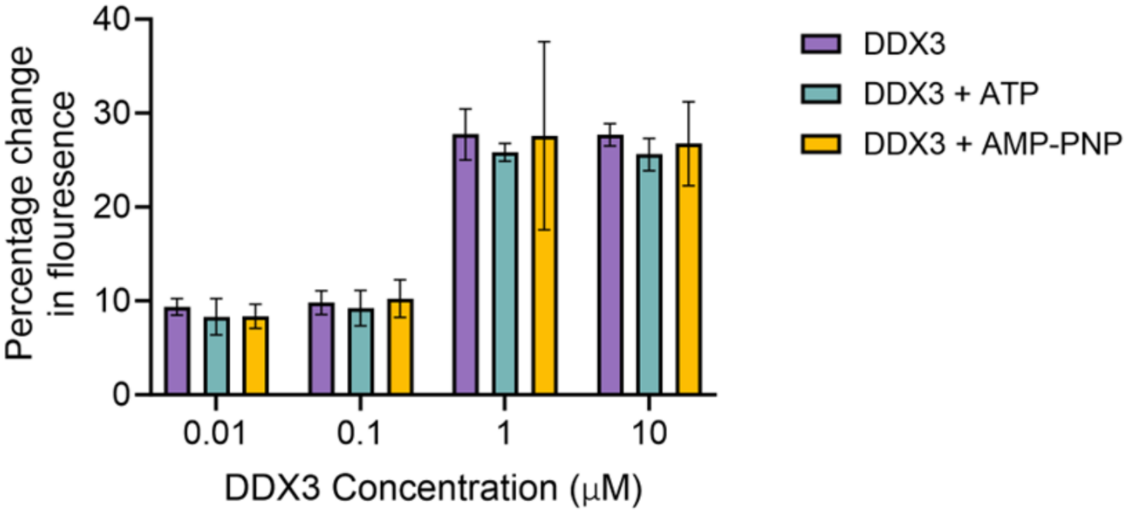
